# Gene Regulatory Network Simulations and Benchmarking with GeneSPIDER2

**DOI:** 10.64898/2026.12.12.773499

**Authors:** Erik L.L. Sonnhammer

**Affiliations:** Department of Biochemistry and Biophysics, Stockholm University, Science for Life Laboratory, Box 1031, 17121 Solna, Sweden

## Abstract

Gene regulatory networks (GRNs) represent the complex interactions between genes and their regulatory elements, forming the foundation of cellular function and behavior. Accurate inference of GRNs from gene expression data is a central challenge in systems biology, requiring robust computational methods and rigorous benchmarking approaches. GeneSPIDER2 (Generation and Simulation Package for Informative Data ExploRation, version 2) is a comprehensive MATLAB toolbox designed for GRN simulation, inference, and benchmarking with controlled network and data properties. This protocol provides a detailed guide for using GeneSPIDER2 to generate synthetic gene regulatory networks with realistic topological properties, simulate both bulk and single-cell gene expression data under various perturbation conditions, infer GRNs using multiple computational methods, and benchmark inference performance against ground truth networks. The protocol covers the theoretical foundations of GRN modeling, including the mathematical framework for network stability and data simulation, and practical implementation steps for working with both synthetic and experimental data. This comprehensive approach enables researchers to evaluate GRN inference methods under controlled conditions, understand the impact of network and data properties on inference accuracy, and apply these methods to real biological datasets. The entire workflow can be completed in approximately 2-4 hours for small networks (50-100 genes) and scales to large-scale networks (thousands of genes) with appropriate computational resources.

## 1. Introduction

### 1.1. Background and Rationale

Gene regulatory networks are fundamental to understanding how cells coordinate gene expression in response to developmental cues, environmental stimuli, and disease states. The inference of GRNs from high-throughput gene expression data has been an active area of research for over two decades, yielding numerous computational methods that exploit different mathematical and statistical frameworks (1). However, evaluating the accuracy and reliability of these methods remains challenging due to the lack of complete ground truth networks in biological systems and the difficulty in controlling experimental conditions.

The advent of single-cell RNA sequencing (scRNA-seq) technologies has revolutionized our ability to measure gene expression at unprecedented resolution, enabling the inference of cell-type-specific regulatory networks and the study of cellular heterogeneity (2). Recent developments in CRISPR-based perturbation screens, such as Perturb-seq and CROP-seq, have further enhanced our capacity to probe gene function by combining genetic perturbations with single-cell transcriptomics (3, 4). These experimental advances necessitate computational tools that can simulate realistic perturbed single-cell data for benchmarking inference methods.

GeneSPIDER2 addresses these needs by providing a unified framework for generating synthetic GRNs with biologically realistic properties, simulating gene expression data under various experimental designs, and benchmarking inference performance. The toolbox builds upon the original GeneSPIDER (5) with major improvements including: (i) the ability to generate large-scale GRNs (up to 20,000 genes) with scale-free degree distributions and modular structure, (ii) simulation of perturbed single-cell RNA-seq data with realistic noise characteristics, and (iii) enhanced computational efficiency and stability (6).

### 1.2. Theoretical Framework

#### 1.2.1. Gene Regulatory Network Representation

In GeneSPIDER2, a GRN is represented as a directed, weighted, and signed adjacency matrix *A* ∈ ℝ^*g*×*g*^, where *g* is the number of genes. Each element *a*_*ij*_ represents the regulatory effect of gene *j* on gene *i*, where positive values indicate activation, negative values indicate repression (See Note 10), and zero indicates no direct interaction. It is critical to note that in GeneSPIDER2, the direction of regulation is from column to row, which is the opposite of some other network representations and must be carefully considered when interpreting results or converting to/from other formats.

The steady-state relationship between gene perturbations and the resulting gene expression changes can be described by a linear time-invariant system:

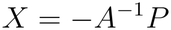

where *X* ∈ ℝ^*g*×*e*^ is the noise-free gene expression matrix representing logarithmic fold-changes relative to control, *P* ∈ ℝ^*g*×*e*^ is the perturbation design matrix defining which genes are perturbed in each of *e* experiments or cells, and *A*^-1^ is often referred to as the static gain matrix *G* (6). This formulation assumes that the network reaches a new steady state following each perturbation, which is reasonable for knockdown experiments with sufficient time for the system to equilibrate.

#### 1.2.2. Network Stability

For a GRN to be biologically meaningful and mathematically tractable, it must be stable. Stability ensures that small perturbations do not lead to unbounded gene expression changes. A linear system represented by matrix *A* is stable if all eigenvalues of *A* have negative real parts. In GeneSPIDER2, network stability is characterized by the Interampatteness (IAA) degree, which relates to the spectral properties of the network matrix (5).

The stabilization procedure in GeneSPIDER2 adjusts the weights of the network to achieve a desired IAA level while preserving the network topology. This is accomplished through an iterative algorithm that scales the edge weights until the maximum real part of the eigenvalues falls within a specified range. Three stability levels are available: low (more stable, slower dynamics), medium, and high (less stable, faster dynamics).

#### 1.2.3. Scale-Free Network Generation

Biological gene regulatory networks typically exhibit scale-free topology, characterized by a power-law degree distribution where a few hub genes have many connections while most genes have few connections (7). GeneSPIDER2 generates scale-free networks using the Barabási-Albert preferential attachment model (8). For large-scale networks, the toolbox employs a novel stitching algorithm that combines multiple small scale-free subnetworks (subGRNs).

The probability *P* of creating a connection to a node with degree *x* during the stitching process is given by:

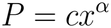

where *c* is a normalization constant and α is the exponent of the power-law distribution, which can be adjusted to match the properties of known biological networks (6). This approach enables the generation of large GRNs (thousands of genes) with controllable modularity while maintaining computational efficiency and network stability.

#### 1.2.4. Signal-to-Noise Ratio and Data Simulation

GeneSPIDER2 simulates noisy gene expression data by adding Gaussian noise to the noise-free expression matrix. The Signal-to-Noise Ratio (SNR) is a critical parameter that controls the amount of noise in the simulated data. The standard deviation of the noise (σ_E_) is calculated based on the desired SNR:

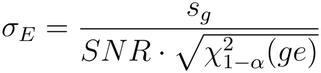

where *s*_*g*_ is the *g*-th singular value of the noise-free expression matrix *X*, α is the significance level (typically 0.05), and 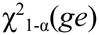 is the chi-square distribution quantile with *ge* degrees of freedom (5). The noisy expression data is then obtained as:

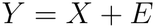

where *E* ∈ ℝ^*g*×*e*^ is a matrix of independent Gaussian noise with standard deviation σ_E_.

#### 1.2.5. Single-Cell Data Simulation

Single-cell RNA-seq data presents unique characteristics that differ from bulk RNA-seq, including lower read counts, higher technical noise, and the presence of dropout events where genes fail to be detected despite being expressed. GeneSPIDER2 models these features through a multi-step simulation process.

First, a simulated control count (SCC) matrix *M*_SCC_ is generated to represent baseline expression levels. The mean count for each gene (μ_NB_) is drawn from a negative binomial distribution with probability *p*_NB_ and number of successes *R* = 1:

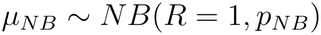

The count distribution for each gene across cells is then drawn from a lognormal distribution using μ_NB_ and the standard deviation of the fold-change data (6). To create a clustered data structure reflecting cellular heterogeneity, cells are assigned to clusters, and cluster-specific means (μ_1_ for within-cluster and μ_2_ for outside-cluster, where μ_1_ > μ_2_) are used to modulate expression levels.

The raw UMI counts are obtained by combining the fold-change data with the SCC matrix:

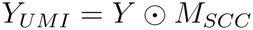

where ⊙ denotes element-wise multiplication after taking the inverse logarithm of *Y*.

Finally, dropout events are simulated using a probabilistic model. The dropout probability for a given expression level μ is given by:

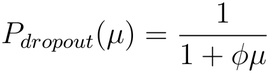

where φ is a dispersion parameter controlling the variance (6). A binary dropout matrix *E*_D_ is constructed by drawing uniform random numbers and comparing them to the dropout probability. The final single-cell data with dropouts is:

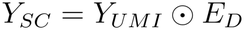

GeneSPIDER2 thus has a common framework for generating bulk and single cell data. When generating the latter, first a bulk-type fold-change expression data matrix is simulated for a given GRN. This data is then converted to single-cell type expression data with the above described methods.

### 1.3. Overview of the chapter

This chapter is organized into four main sections following this introduction. The Materials section describes the software requirements, hardware recommendations, and data structures used by GeneSPIDER2. The Methods section provides step-by-step procedures for the entire workflow of generating GRNs, simulating gene expression data, performing GRN inference, and benchmarking inference performance locally or on the online GRN Benchmark platform. The Notes section contains important technical considerations, troubleshooting tips, and best practices for using GeneSPIDER2 effectively.

## 2. Materials

### 2.1. Software Requirements

1. MATLAB (The MathWorks, Natick, MA, USA): Version R2019b or later is required. GeneSPIDER2 has been tested on MATLAB R2019b through R2024a. The toolbox requires the following MATLAB toolboxes:
  - Statistics and Machine Learning Toolbox
  - Optimization Toolbox
  - Parallel Computing Toolbox (optional, for accelerated computations)
2. GeneSPIDER2: Available from Bitbucket at https://bitbucket.org/sonnhammergrni/genespider or via DOI: 10.5281/zenodo.10949060. The software is distributed under the GPLv3 license.

### 2.2. Hardware Requirements

1. Minimum requirements:
  - Processor: Multi-core CPU (Intel Core i5 or equivalent)
  - RAM: 8 GB for networks up to 100 genes; 32 GB for networks with 1,000+ genes
  - Storage: 10 GB free disk space for software and data
2. Recommended specifications:
  - Processor: Multi-core CPU (Intel Core i7 or AMD Ryzen 7, 8+ cores)
  - RAM: 64 GB for optimal performance with large-scale networks
  - Storage: Solid-state drive (SSD) with 50+ GB free space

### 2.3. Installation and Setup of GeneSPIDER2

1. Download GeneSPIDER2 from the Bitbucket repository (https://bitbucket.org/sonnhammergrni/genespider) or Zenodo (DOI: 10.5281/zenodo.10949060).
2. Extract the downloaded archive to a directory of your choice (e.g. C:\src\GeneSPIDER2 on Windows or ~/src/GeneSPIDER2 on macOS/Linux).
3. Open MATLAB and navigate to the GeneSPIDER2 directory.
4. Add GeneSPIDER2 and all subdirectories to the MATLAB path:

~~~
clear all;
addpath(genpath(‘path/to/GeneSPIDER2’));
~~~

Replace ‘path/to/GeneSPIDER2’ with the actual path to your GeneSPIDER2 installation (Note 1).

5. Verify the installation by checking that key functions are accessible:

~~~
which datastruct.scalefree2
which Methods.LSCON
~~~

These commands should return the full path to the respective functions. If they return an error, ensure the path was added correctly.

### 2.4. Data Structures

#### 2.4.1. Network Matrix (A)

The network adjacency matrix is a square matrix where rows represent target genes and columns represent regulator genes. Non-zero elements indicate regulatory interactions. Example structure for a 5-gene network:

~~~
    G1    G2   G3   G4   G5
G1  0.0  0.0  0.0  0.0  0.9
G2 -0.5  0.0  0.25 0.0 -0.7
G3 -0.9  0.0  0.0  0.0  0.0
G4  0.0  0.0 -0.8  0.0  0.0
G5  0.0  0.0  0.56 0.77 0.0
~~~

See Figure 1 for a rendering of this example GRN.

**Figure 1.**
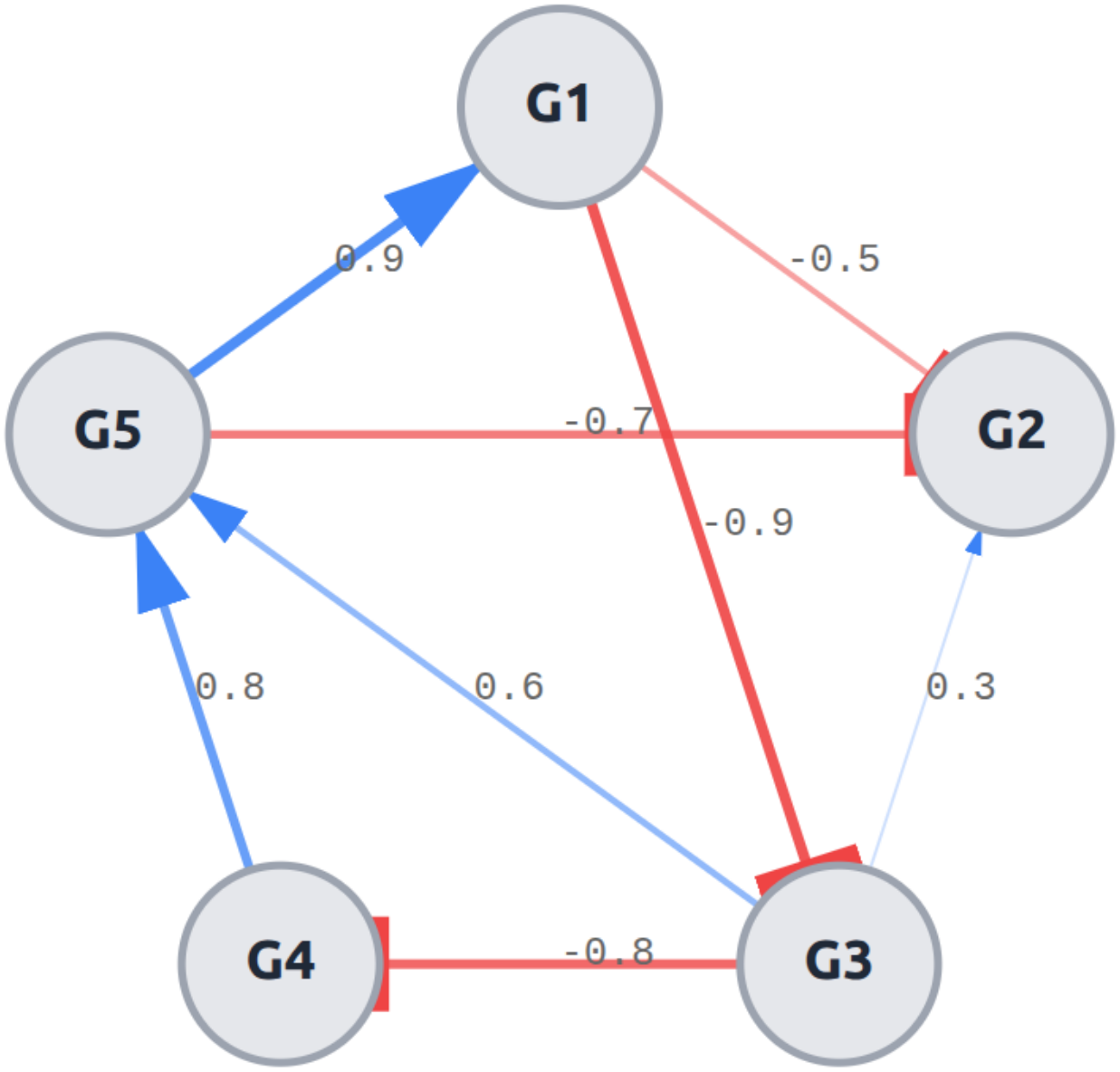
Drawing of the example GRN, also shown as a matrix. Blue arrows indicate activation (positive values) red arrows indicate inhibition (negative values).

#### 2.4.2. Perturbation Matrix (P)

The perturbation design matrix specifies which genes are perturbed in each experiment or cell. For knockdown experiments, the matrix typically contains −1 for perturbed genes and 0 for non-perturbed genes. For *g* genes with three replicates per gene, the matrix has dimensions *g* × 3*g*:

~~~
% P = −[eye(g) eye(g) eye(g)];
% This creates a matrix where each gene is knocked down in two experiments
~~~

#### 2.4.3. Expression Matrix (Y)

The gene expression matrix contains measured (or simulated) expression values. For bulk data, values typically represent log fold-changes relative to control. For single-cell data, values represent UMI counts (raw counts) or normalized expression values. Matrix dimensions are *g* × *e*, where *e* is the number of experiments or cells.

#### 2.4.4. Dataset Object (D)

GeneSPIDER2 uses a structured data object to organize all information needed for inference and analysis. The Dataset object contains the following fields:

~~~
D.network  % The true network adjacency matrix (for synthetic data)
D.E        % Noise matrix (output noise)
D.F        % Input noise matrix
D.Y        % Gene expression matrix
D.P        % Perturbation design matrix
D.lambda   % Noise variance parameters [σ^2^_Y, σ^2^_P]
D.cvY    % Covariance matrix of output noise
D.cvP    % Covariance matrix of input noise
D.sdY    % Standard deviation of output noise
D.sdP    % Standard deviation of input noise
~~~

### 2.5. Example Datasets

GeneSPIDER2 includes example datasets for testing and learning:

1. Real bulk data: K562 cell line expression data (Y_bulk_k562.mat, P_bulk_k562.mat)
2. Real single-cell data: K562 cell line Perturb-seq data (Y_sc_k562.mat, P_sc_k562.mat) and Calu-3 (Y_sc_calu3.mat, P_sc_calu3.mat)

## 3. Methods

This section provides step-by-step procedures with code snippets for: (i) generating realistic GRNs, (ii) simulating bulk gene expression data with perturbations, (iii) simulating single-cell RNA-seq data with perturbations, (iv) performing GRN inference using various methods, (v) benchmarking inference performance, (vi) working with experimental data, and (vii) preparing data for the online GRN Benchmark platform.

### 3.1. Generating Synthetic Scale-Free Gene Regulatory Networks

### 3.1.1. Creating a Small Scale-Free Network

The following procedure generates a small-scale GRN (50-100 genes) with scale-free topology and ensures network stability.

1. Clear the workspace and add GeneSPIDER2 to the path:
clear all;
addpath(genpath(‘path/to/GeneSPIDER2’));
~~~
2. Define the network size (number of genes):
N = 50; % Network size (number of genes)
~~~
3. Specify the desired average sparsity (average number of edges per node):
S = 3; % Average of 3 edges per node
~~~
4. Generate the scale-free network topology:
A = datastruct.scalefree2(N, S);
This function uses the Barabási-Albert preferential attachment model to create a scale-free network. The resulting matrix `A` contains random weights drawn from a uniform distribution.
5. Stabilize the network to ensure biological feasibility:
A = datastruct.stabilize(A, ‘iaa’, ‘low’);
The stabilization procedure adjusts edge weights while preserving topology. The ‘low’ IAA setting produces more stable dynamics. Other options are ‘medium’ and ‘high’ (See Note 9).
6. Create a Network object:
Net = datastruct.Network(A, ‘myNetwork’);
The Network object encapsulates the adjacency matrix and computes derived properties including the static gain matrix (`Net.G`).
7. Examine network properties:
% View the adjacency matrix
disp(‘Network adjacency matrix:’);
disp(A);
% Check network stability (all eigenvalues should have negative real parts)
eigvals = eig(A);
disp(‘Eigenvalues of network matrix:’);
disp(eigvals);
disp([‘Maximum real part: ‘, num2str(max(real(eigvals)))]);
% Calculate degree distribution
in_degree = sum(A ~= 0, 2); % In-degree (column sum)
out_degree = sum(A ~= 0, 1)’; % Out-degree (row sum)
disp([‘Average in-degree: ‘, num2str(mean(in_degree))]);
disp([‘Average out-degree: ‘, num2str(mean(out_degree))]);
~~~

#### 3.1.2. Creating Large-Scale Networks

For networks with hundreds to thousands of genes, use the large-scale network generation function.

1. Define the network size and sparsity: ~~~
m = 1000; % Network size (500 genes)
Savg = 3; % Average sparsity
~~~
2. Generate the large-scale network (See Note 3): ~~~
A = datastruct.large_scalefree(m, Savg);
~~~ This function employs the subGRN stitching algorithm to efficiently generate large networks. The resulting network exhibits scale-free topology (See Note 8) and modular structure (6).
3. Create a Network object and verify properties: ~~~
Net = datastruct.Network(A, ‘large_network’);
% Check basic properties
fprintf(‘Network size: %d genes\n’, size(A, 1));
fprintf(‘Number of edges: %d\n’, nnz(A));
fprintf(‘Average degree: %.2f\n’, nnz(A) / size(A, 1));
~~~ See Figure 2 for a rendering of a generated GRN.

**Figure 2.**
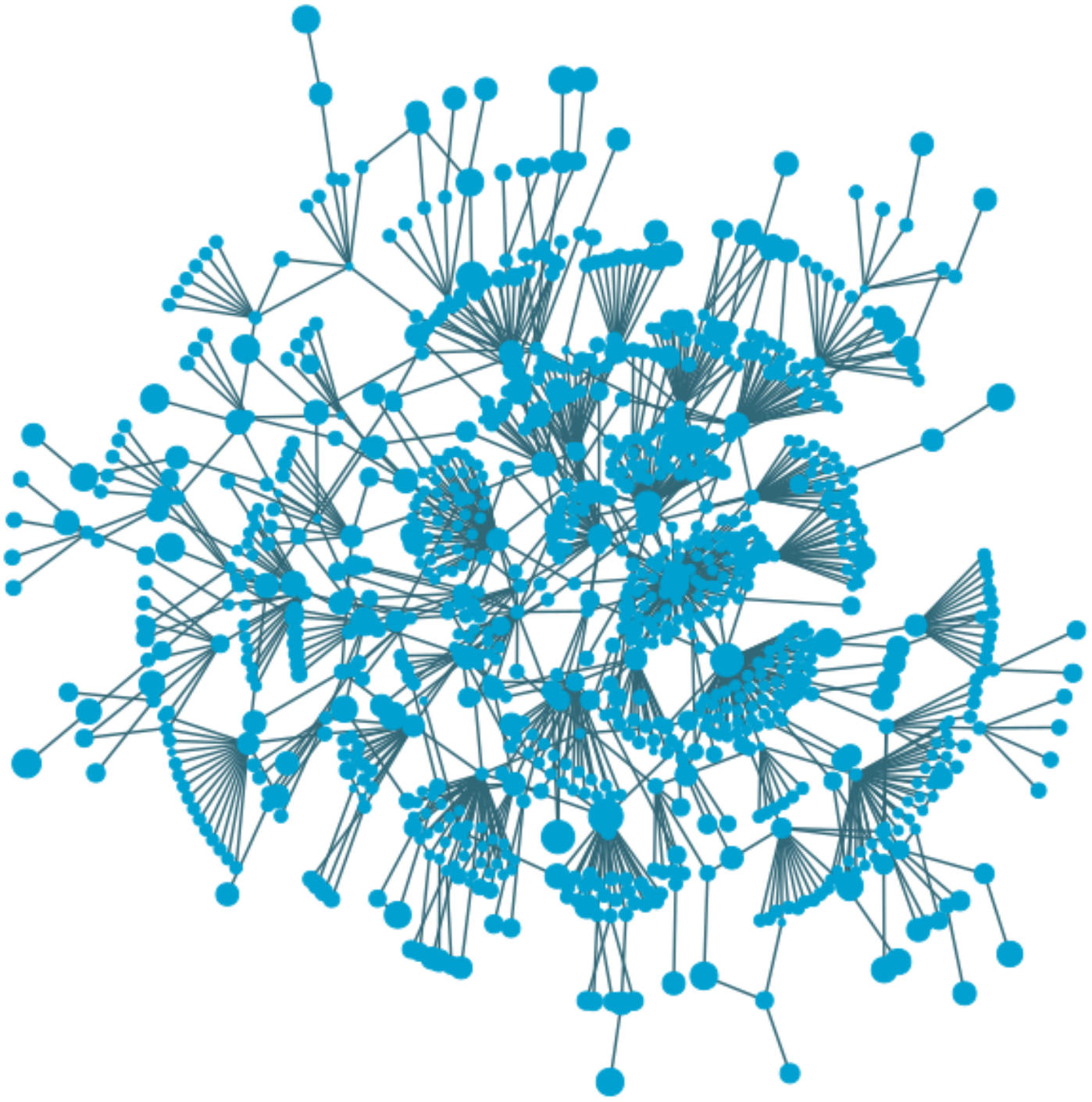
A GRN of 1000 genes generated with GeneSPIDER’s large_scalefree function.

### 3.2. Simulating Bulk Gene Expression Data with Perturbations

This procedure simulates gene expression data from knockdown perturbation experiments.

1. Create or load a network (following Section 3.1): ~~~
N = 50;
S = 3;
A = datastruct.scalefree2(N, S);
A = datastruct.stabilize(A, ‘iaa’, ‘low’);
Net = datastruct.Network(A, ‘myNetwork’);
~~~
2. Define the perturbation design matrix. For three replicates of each gene knockdown: ~~~
P = −[eye(N) eye(N) eye(N)]; % Knockdown each gene thrice
~~~
3. Calculate the noise-free expression matrix using the static gain: ~~~
X = Net.G * P; % G is the static gain matrix (inverse of A)
~~~
4. Define the signal-to-noise ratio: ~~~
SNR = 0.1; % 0.1 = medium noise, 1 = low noise, 0.01 = high noise
~~~
5. Calculate the noise standard deviation: ~~~
s = svd(X); % Singular value decomposition
stdE = s(N) / (SNR * sqrt(chi2inv(1 − analyse.Data.alpha, numel(P))));
~~~ The variable `analyse.Data.alpha` is typically set to 0.01 (99% confidence level).
6. Generate noise matrices: ~~~
E = stdE * randn(size(P)); % Output noise (measurement noise)
F = zeros(size(P)); % Input noise (assumed zero for knockdowns)
~~~
7. Construct the Dataset object: ~~~
D(1).network = Net.network; % Store the true network
D(1).E = E;                 % Noise matrix
D(1).F = F;                 % Input noise matrix
D(1).Y = X + E;      % Noisy expression data
D(1).P = P;                 % Perturbation design
D(1).lambda = [stdE^2, 0];  % Noise variances
D(1).cvY = D.lambda(1) * eye(N); % Covariance of output noise
D(1).cvP = zeros(N);        % Covariance of input noise
D(1).sdY = stdE * ones(size(D.P)); % Standard deviation of output noise
D(1).sdP = zeros(size(D.P)); % Standard deviation of input noise
~~~
8. Create the Dataset object: ~~~
Data = datastruct.Dataset(D, Net);
~~~
9. Save the data (optional): ~~~
save(‘synthetic_bulk_data.mat’, ‘Data’, ‘Net’, ‘A’, ‘P’);
~~~

### 3.3. Simulating Single-Cell RNA-seq Data with Perturbations

This procedure simulates perturbed single-cell RNA-seq data with realistic noise characteristics including dropouts and count distributions.

1. Create or load a large-scale network: ~~~
m = 500; % Number of genes
Savg = 3; % Average sparsity
A = datastruct.large_scalefree(m, Savg);
~~~
2. Define the perturbation design for single-cell experiments. For 20 cells per gene perturbation: ~~~
cn = 20; % Number of cells per gene perturbation
P = -repmat(eye(m), 1, cn); % Total of m * cn cells
~~~
3. Set the noise level: ~~~
SNR = 0.1; % Signal-to-noise ratio
~~~
4. Generate single-cell data using the scdata function (See Note 4): ~~~
[Y, X, Ed, Eg, SCC] = datastruct.scdata(A, P, ‘SNR’, SNR, ‘raw_counts’, false);
~~~ This function performs the complete single-cell data simulation pipeline returning:
  - `Y`: Final single-cell expression data (with dropouts)
  - `X`: Noise-free fold-change expression
  - `Ed`: Dropout noise matrix
  - `Eg`: Gaussian noise matrix
  - `SCC`: Simulated control count matrix
  For raw UMI count data instead of fold-change data, set `‘raw_counts’` to `true`: ~~~
[Y, X, Ed, Eg, SCC] = datastruct.scdata(A, P, ‘SNR_model’, “SNR_vov”, ‘SNR’, SNR,
‘raw_counts’, true);
~~~
5. Construct a Dataset object for single-cell data: ~~~
D(1).network = A;
D(1).E = Ed .* Eg; % Total noise (dropouts and Gaussian)
D(1).F = zeros(size(P));
D(1).Y = Y; % Single-cell expression data
D(1).P = P; % Perturbation design matrix
% Calculate noise parameters
stdE = sqrt(var(X(:)) / SNRv);
D(1).lambda = [stdE^2, 0];
D(1).cvY = D.lambda(1) * eye(m);
D(1).cvP = zeros(m);
D(1).sdY = stdE * ones(size(D.P));
D(1).sdP = zeros(size(D.P));
~~~
6. Create the Network and Dataset objects: ~~~
Net = datastruct.Network(A, ‘scNetwork’);
Data = datastruct.Dataset(D, Net);
~~~
7. Examine single-cell data properties and visualize the data with a tSNE plot of the cells: ~~~
% Calculate mean expression and variance
mean_expr = mean(Y, 2);
var_expr = var(Y, 0, 2);
% Calculate dropout rate per gene
dropout_rate = sum(Y == 0, 2) / size(Y, 2);
fprintf(‘Mean expression range: [%.2f, %.2f]\n’, min(mean_expr), max(mean_expr));
fprintf(‘Mean dropout rate: %.2f%%\n’, mean(dropout_rate) * 100);
% Make a 2D tSNE plot of the cells
XY = tsne(Y’);
figure
gscatter(XY(:,1),XY(:,2))
~~~ See Figure 3 for the tSNE visualization of the simulated single-cell data.

**Figure 3.**
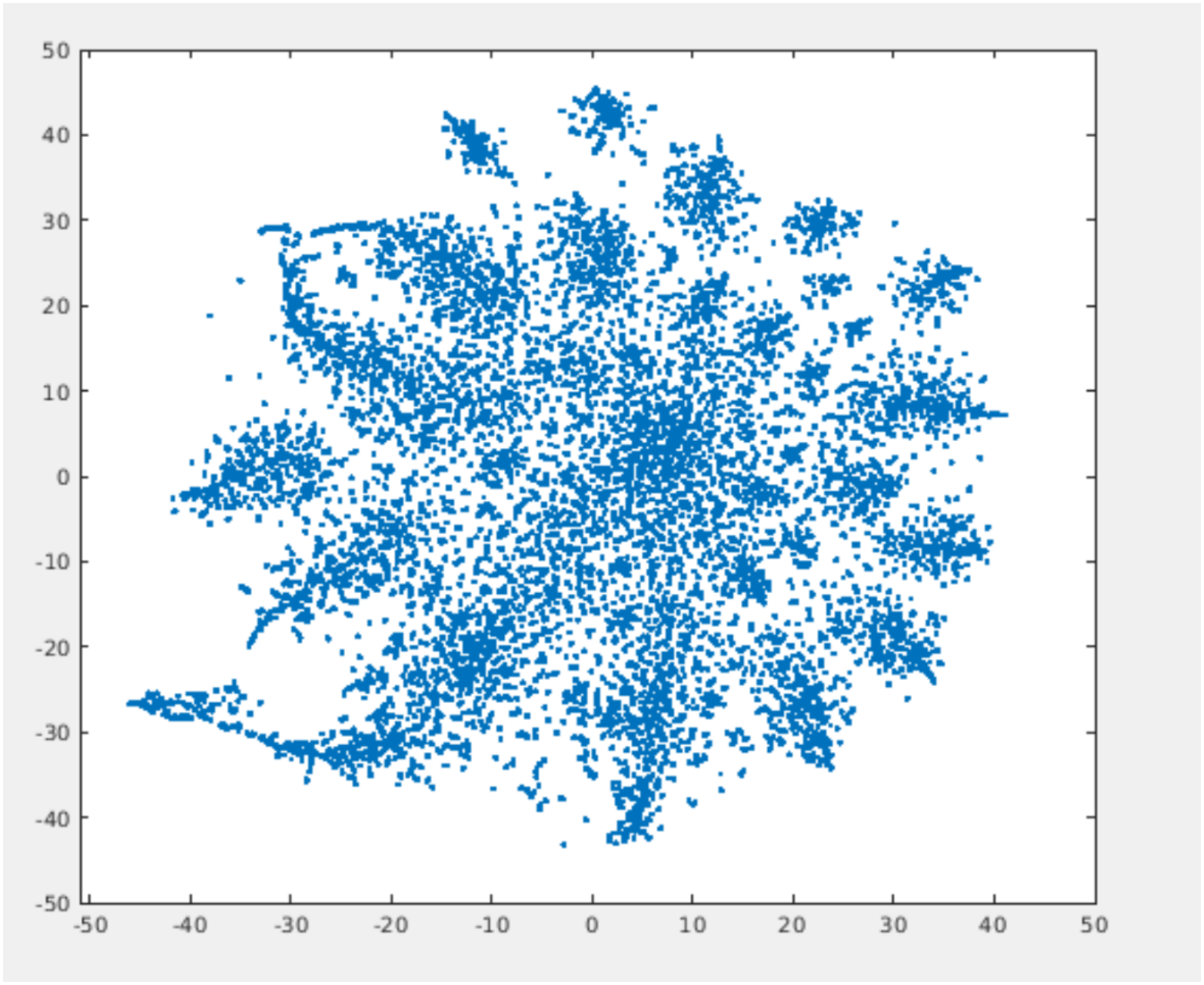
Low-dimensional rendering by tSNE of the cells in GeneSPIDER simulated data, 10000 cells and 500 genes.

### 3.4. Gene Regulatory Network Inference

#### 3.4.1. Basic Network Inference

GeneSPIDER2 includes multiple inference methods that can exploit perturbation information (See Note 6). This section demonstrates the LSCON (Least Squares Cut-Off with Normalization) method, which has shown robust performance across various data types (5).

1. Load or create a Dataset object (from Section 3.2 or 3.3).
2. Define the regularization parameter range (ζ values): ~~~
zeta = logspace(−3, 0, 30); % 30 networks spanning the sparsity spectrum
~~~ The regularization parameter ζ controls network sparsity. Lower values produce denser networks, while higher values produce sparser networks. Using a range of values allows exploration of the full precision-recall curve (See Note 7).
3. Select an inference method: ~~~
infMethod = ‘LSCON’; % Other options: ‘Zscore’, ‘lasso’, ‘ridgeco’, ‘GENIE3’, etc.
~~~
4. Perform network inference: ~~~
[Aest, z] = Methods.(infMethod)(Data, zeta);
~~~ The function returns:
  - `Aest`: A 3D array of inferred networks (g × g × length(zeta))
  - `z`: The actual ζ values used (may differ from input)
5. Select a specific network from the ζ spectrum: ~~~
Aest_selected = Aest(:, :, 25); % Select the 25th network
~~~
6. Visualize the sparsity of the inferred networks (See Figure 4): ~~~
% Calculate sparsity for each ζ
s = size(Aest, 1);
sparsity = squeeze(sum(sum(Aest ~= 0, 1), 2)) / s
figure;
semilogx(z, sparsity, ‘LineWidth’, 2);
xlabel(‘Regularization parameter \zeta’);
ylabel(‘Sparsity - number of inferred edges per node’);
title(‘Sparsity of inferred GRN as a function of \zeta’);
fontsize(14,”points”)
grid on;
~~~

**Figure 4.**
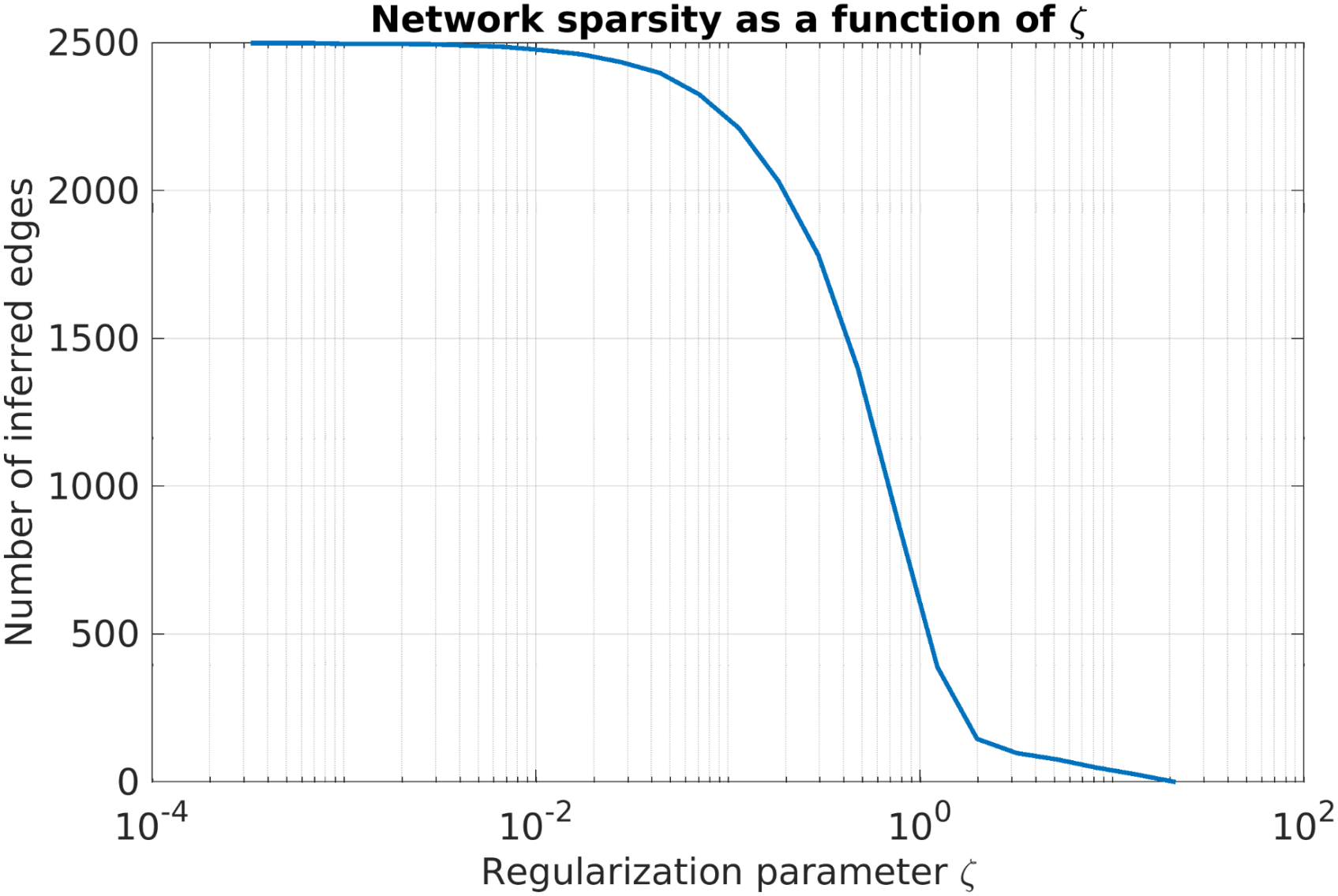
The sparsity of 30 GRNs inferred by LSCON in GeneSPIDER as a function of the regularization parameter zeta.

#### 3.4.2. Inference from Experimental Data

This procedure demonstrates how to perform GRN inference on real bulk RNA-seq data.

1. Load experimental expression and perturbation data: ~~~
load(‘data/Y_bulk_k562.mat’); % Load expression data
load(‘data/P_bulk_k562.mat’); % Load perturbation design
Y = Y_bulk_k562;
P = P_bulk_k562;
~~~
2. Determine the number of genes: ~~~
N = size(Y, 1);
~~~
3. Create an empty network (since the true network is unknown): ~~~
A = zeros(N);
Net = datastruct.Network(A, ‘experimentalNetwork’);
~~~
4. Estimate noise parameters from the data: ~~~
stdE = std(Y(:)); % Estimate noise from expression variance
~~~
5. Construct the Dataset object: ~~~
D(1).network = Net.network;
D(1).E = zeros(size(Y)); % Unknown true noise
D(1).F = zeros(size(P));
D(1).Y = Y;              % Experimental expression data
D(1).P = P;              % Experimental perturbation design
D(1).lambda = [stdE^2, 0];
D(1).cvY = D.lambda(1) * eye(N);
D(1).cvP = zeros(N);
D(1).sdY = stdE * ones(size(D.P));
D(1).sdP = zeros(size(D.P));
Data = datastruct.Dataset(D, Net);
~~~
6. Perform inference: ~~~
zeta = logspace(−6, 0, 30);
infMethod = ‘LSCON’;
[Aest, z] = Methods.(infMethod)(Data, zeta);
~~~
7. Save the inferred networks: ~~~
save(‘inferred_networks_k562.mat’, ‘Aest’, ‘z’, ‘Data’);
~~~

### 3.5. Benchmarking GRN Inference Performance

#### 3.5.1. Basic Performance Metrics

When the true network is known (synthetic data), GeneSPIDER2 can compute standard performance metrics including AUROC, AUPR, precision, recall, and F1-score (See Notes 11 and 12).

1. Ensure you have both the true network and inferred networks: ~~~
% True network from Net object
A_true = Net.A;
% Inferred networks from inference procedure
% Aest is g × g × n_zeta array
~~~
2. Create a CompareModels object: ~~~
M = analyse.CompareModels(Net, Aest);
~~~ This function computes performance metrics for all networks in the ζ spectrum.
3. Display key performance metrics: ~~~
% Area Under Receiver Operating Characteristic curve fprintf(‘AUROC: %.4f\n’, M.AUROC);
% Area Under Precision-Recall curve fprintf(‘AUPR: %.4f\n’, M.AUPR);
% Maximum F1-score across ζ values fprintf(‘Max F1-score: %.4f\n’, max(M.F1));
% Find the ζ index with maximum F1-score
[max_f1, best_idx] = max(M.F1);
fprintf(‘Best ζ index: %d (ζ = %.6f)\n’, best_idx, z(best_idx));
~~~
4. Visualize performance curves (See Figure 5): ~~~
figure(‘Position’, [100, 100, 1200, 400]);
% Precision-Recall curve
subplot(1, 3, 1);
plot(M.sen, M.pre, ‘LineWidth’, 2);
xlabel(‘Recall’);
ylabel(‘Precision’);
title([‘Precision-Recall Curve (AUPR = ‘, num2str(M.AUPR, ‘%.3f’), ‘)’]);
grid on;
axis([0 1 0 1]);
% ROC curve subplot(1, 3, 2);
plot(M.comspe, M.sen, ‘LineWidth’, 2);
hold on;
plot([0 1], [0 1], ‘k--’); % Diagonal reference line
xlabel(‘False Positive Rate’);
ylabel(‘True Positive Rate’);
title([‘ROC Curve (AUROC = ‘, num2str(M.AUROC, ‘%.3f’), ‘)’]);
grid on;
axis([0 1 0 1]);
% F1-score vs. regularization parameter
subplot(1, 3, 3);
semilogx(z, M.F1, ‘LineWidth’, 2);
xlabel(‘Regularization parameter \zeta’);
ylabel(‘F1-score’);
title([‘F1-score vs. \zeta (Max F1 = ‘, num2str(max(M.F1), ‘%.3f’), ‘)’]);
grid on;
~~~
5. Extract the best network: ~~~
Aest_best = Aest(:, :, best_idx);
% Compare edge statistics
true_edges = nnz(A_true);
inferred_edges = nnz(Aest_best);
true_pos = nnz((A_true ~= 0) & (Aest_best ~= 0));
fprintf(‘True network edges: %d\n’, true_edges);
fprintf(‘Inferred network edges: %d\n’, inferred_edges);
fprintf(‘True positives: %d\n’, true_pos);
fprintf(‘Precision: %.4f\n’, true_pos / inferred_edges);
fprintf(‘Recall: %.4f\n’, true_pos / true_edges);
~~~

**Figure 5.**
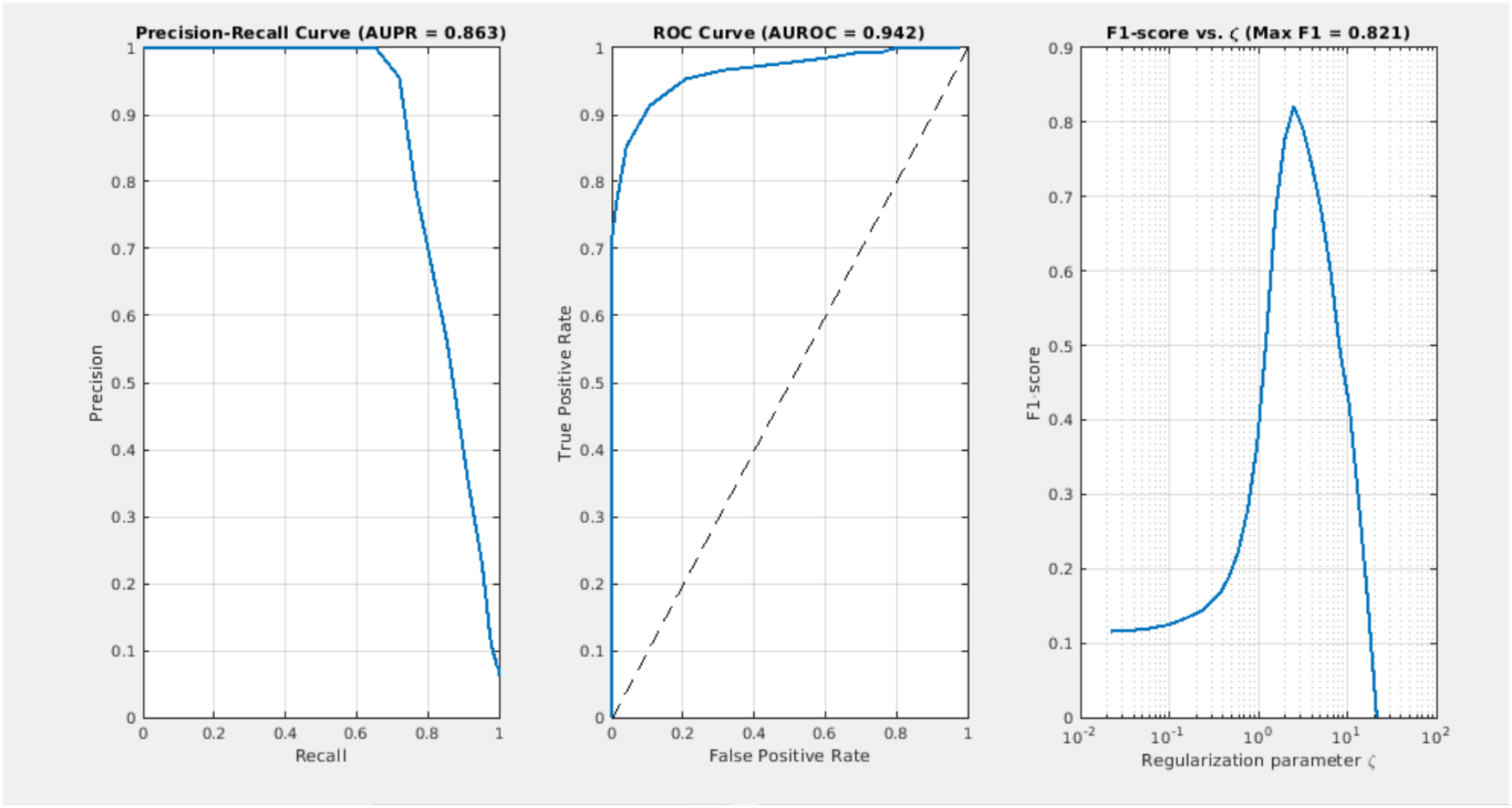
GRN inference performance, showing benchmarking results in terms of Precision-Recall, Receiver Operating Characteristic, and F1-score curves. Also shown are the areas under the first two curves, AUPR and AUROC, and the maximum F1-score.

### 3.5.2. Comparing Multiple Inference Methods

This procedure compares the performance of different inference algorithms on the same dataset.

1. Define a list of inference methods to compare: ~~~
methods = {‘LSCON’, ‘lasso’, ‘ridgeco’, ‘GENIE3’, ‘CLR’};
n_methods = length(methods);
~~~
2. Initialize storage for results: ~~~
  results = struct();
  for i = 1:n_methods
  results(i).method = methods{i};
end
~~~
3. Perform inference with each method: ~~~
zeta = logspace(−3, 0, 30);
for i = 1:n_methods
    fprintf(‘Running %s…\n’, methods{i});
    tic;
    [Aest, z] = Methods.(methods{i})(Data, zeta);
    results(i).time = toc;
    results(i).Aest = Aest;
    results(i).z = z;
    % Compute performance metrics
    M = analyse.CompareModels(Net, Aest);
    results(i).AUROC = M.AUROC;
    results(i).AUPR = M.AUPR;
    results(i).maxF1 = max(M.F1);
    results(i).Precision = M.pre;
    results(i).Recall = M.sen;
    results(i).F1 = M.F1;
    fprintf(‘AUROC: %.4f, Max F1: %.4f, Time: %.2f s\n’, …
    M.AUROC, max(M.F1), results(i).time);
end
~~~
4. Create a comparative visualization (See Figure 6): ~~~
figure(‘Position’, [100, 100, 1000, 800]);
% AUROC comparison
subplot(2, 2, 1);
auroc_values = [results.AUROC];
bar(auroc_values);
set(gca, ‘XTickLabel’, methods);
ylabel(‘AUROC’);
title(‘AUROC Comparison’);
ylim([0 1]);
grid on;
% Max F1-score comparison
subplot(2, 2, 2);
f1_values = [results.maxF1];
bar(f1_values);
set(gca, ‘XTickLabel’, methods);
ylabel(‘Max F1-score’);
title(‘F1-score Comparison’);
ylim([0 1]);
grid on;
% Precision-Recall curves
subplot(2, 2, 3);
hold on;
colors = lines(n_methods);
for i = 1:n_methods
    plot(results(i).Recall, results(i).Precision, …
         ‘LineWidth’, 2, ‘Color’, colors(i, :), …
         ‘DisplayName’, methods{i});
end
xlabel(‘Recall’);
ylabel(‘Precision’);
title(‘Precision-Recall Curves’);
legend(‘Location’, ‘best’);
grid on;
axis([0 1 0 1]);
% Computation time comparison
subplot(2, 2, 4);
time_values = [results.time];
bar(time_values);
set(gca, ‘XTickLabel’, methods);
ylabel(‘Time (seconds)’); title(‘Computation Time’);
grid on;
~~~

**Figure 6.**
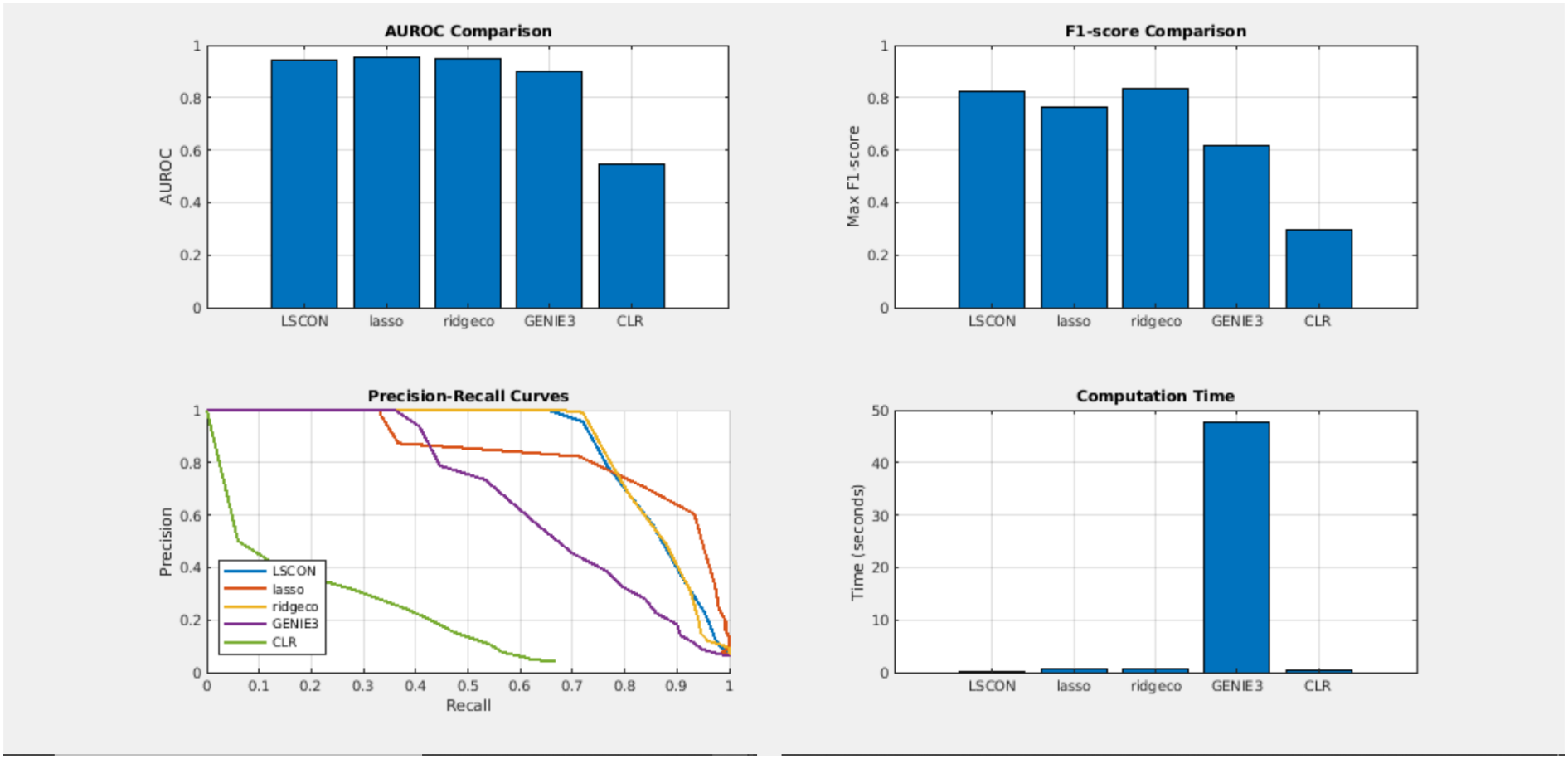
A comparative visualization of benchmark results for the GRN inference methods LSCON, lasso, ridgeco, GENIE3, and CLR that were used to infer GRNs using data simulated by GeneSPIDER for 50 genes, 3 links/node, 3 replicates, and SNR = 0.1. Results are reported in terms of AUROC, max F1-score, Precision-Recall curves, and compute time.

### 3.6. Benchmarking GRN Inference Performance on the online GRNbenchmark.org Webserver

The GRN Benchmark service (https://grnbenchmark.org/) is a web-based platform for standardized evaluation of GRN inference methods. The workflow is that the user downloads gene expression data that was generated from true GRNs at varying noise levels and by different simulators, GeneNetWeaver and GeneSPIDER. A GRN inference is then made by the user for each dataset, and the output is converted to the required format. Finally, the GRNs are bundled in a zip file and uploaded to the webserver for calculation of benchmark performance measurements.

1. Load data files from GRN Benchmark. Before running this you need to download the datafiles from the webserver by e.g. “wget https://grnbenchmark.org/data/BenchmarkingData.zip; unzip BenchmarkingData.zip” outside of Matlab on a shell prompt, in a subdirectory ‘GRNBenchmark’. Then run the following Matlab code:
clear;
addpath(genpath(‘path/to/GeneSPIDER2’));
tool = “GeneNetWeaver”; % Options: “GeneSPIDER” or “GeneNetWeaver”
noiselevels = {“LowNoise”, “MediumNoise”, “HighNoise”}
pathin = ‘GRNBenchmark/’;
pathout = ‘GRNBenchmark/’;
reps = 5; % Number of replicate networks (usually 5)
~~~
2. Infer a GRN for each noise level and dataset for the GeneNetWeaver benchmark:
for i = 1:length(noiselevels)
    nlev=noiselevels{i};
    for j = 1:reps
       fprintf(‘Processing network %d of %d…\n’, j, reps);
       % Load expression data
       Y_file = sprintf(‘%s%s_%s_Network%d_GeneExpression.csv’, …
                        pathin, tool, nlev, j);
       Y = readtable(Y_file, ‘ReadRowNames’, true);
       gnsnms = string(Y.Properties.RowNames); % Gene names
       Y = table2array(Y);
       % Load perturbation design
       P_file = sprintf(‘%s%s_%s_Network%d_Perturbations.csv’, …
       pathin, tool, nlev, j);
       P = readtable(P_file, ‘ReadRowNames’, true);
       P = table2array(P);
       N = size(Y, 1); % Number of genes
       % Create empty network (true network unknown for benchmarking)
       A = zeros(N);
       Net = datastruct.Network(A, ‘benchmarkNetwork’);
       % Construct Dataset object
       D(1).network = [];
       D(1).E = zeros(size(Y));
       D(1).F = zeros(N);
       D(1).Y = Y;
       D(1).P = P;
       D(1).lambda = [std(Y(:))^2, 0];
       D(1).cvY = D.lambda(1) * eye(N);
       D(1).cvP = zeros(N);
       D(1).sdY = std(Y(:)) * ones(size(D.P));
       D(1).sdP = zeros(size(D.P));
       Data = datastruct.Dataset(D, Net);
       % Perform inference (no cutoff, full network)
       zeta = 0; % Return full network; GRN Benchmark applies cutoff internally infMethod = ‘LSCON’;
       [Aest, z] = Methods.(infMethod)(Data, zeta);
       inet = Aest; % Inferred network
       % Prepare edge list in GRN Benchmark format
       % Convert to signed edges
       wedges = compose(“%9.5f”, round(inet(:), 5)); % Keep weights
       inet(inet < 0) = −1; % Negative regulation
       inet(inet > 0) = 1; % Positive regulation
       edges = inet(:); % Flatten to vector
       % Create edge names (from/to gene pairs)
       s = size(inet, 1);
       nams_edges = [repmat(1:s, 1, s); repelem(1:s, s)]’;
       edges_from = gnsnms(nams_edges(:, 2)); % Regulator (column)
       edges_to = gnsnms(nams_edges(:, 1)); % Target (row)
       nrid = string((1:length(edges_from))’);
       % Create table with required format
       edge_list = table(nrid, edges_from, edges_to, wedges, string(edges));
       allVars = 1:width(edge_list);
       newNames = [“ID”, “Regulator”, “Target”, “Weight”, “Sign”];
       edge_list = renamevars(edge_list, allVars, newNames);
       % Add header row
       Var1 = ““;
       Var2 = “Regulator”;
       Var3 = “Target”;
       Var4 = “Weight”;
       Var5 = “Sign”;
       newNamesTab = table(Var1, Var2, Var3, Var4, Var5);
       newNamesTab = renamevars(newNamesTab, allVars, newNames);
       % Remove zero edges and combine with header
       edge_list(edges == 0, :) = [];
       edge_list2 = [newNamesTab; edge_list];
       % Save to CSV file
       out_file = sprintf(‘%s%s_%s_Network%d_grn.csv’, pathout, tool, nlev, j);
writetable(edge_list2, out_file, ‘QuoteStrings’, true, ‘WriteVariableNames’,
false);
       fprintf(‘Saved %s\n’, out_file); end
end
~~~

The GRN Benchmark format requires specific column names and structure. The Regulator column indicates the source gene (from column in GeneSPIDER2), and the Target column indicates the destination gene (from row in GeneSPIDER2). The Sign column contains −1 for repression, 1 for activation, and the Weight column contains the continuous edge weight.

Now make a zipfile of the inferred GRNs by “cd GRNBenchmark/; zip MyGRNs.zip

*grn.csv” and submit it for benchmarking on (https://grnbenchmark.org/) by uploading MyGRNs.zip. Note that it can take 10-15 minutes before all the results are computed. The benchmark results for this example are shown in Figure 7.

**Figure 7.**
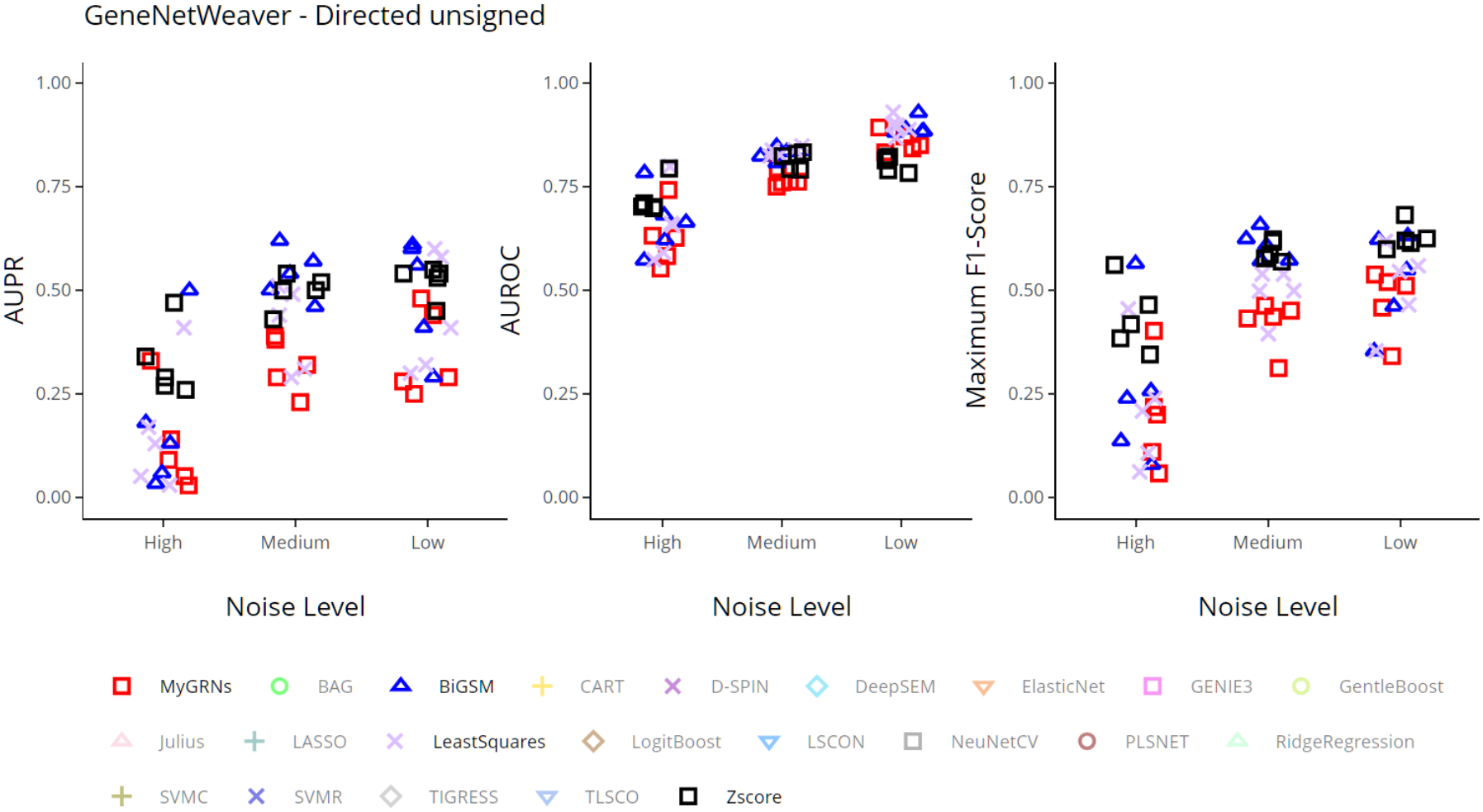
Screenshot from https://grnbenchmark.org/ showing the benchmark results of the code example that uses LSCON for GRN inference. Two more methods, Zscore and BiGSM are shown in the plots for comparison.

### 3.7. Visualization of Inferred Networks

#### 3.7.1. Network Visualization in Matlab

~~~
% Select a network to visualize
Aest_viz = Aest(:, :, 25); % Choose a sparse network in zeta spectrum
G = digraph(Aest_viz, ‘OmitSelfLoops’);
G = rmnode(G, find(indegree(G)==0 & outdegree(G)==0)); % Remove unconnected nodes
figure(‘Position’, [100 100 800 600]);
h = plot(G, ‘Layout’, ‘force’, …
       ‘ArrowSize’, 12, …
       ‘NodeColor’, “#a0a0a0”, …
       ‘MarkerSize’, 7, …
       ‘LineWidth’, 1.5);
% Color edges by regulation type
weights = G.Edges.Weight;
edge_colors = zeros(numedges(G), 3);
edge_colors(weights < 0, 1) = 1; % Red for repression
edge_colors(weights > 0, 3) = 1; % Blue for activation
h.EdgeColor = edge_colors;
title(‘Gene Regulatory Network Inferred by ‘, infMethod);
xlabel(‘Red = Repression, Blue = Activation’);
~~~

The output is shown in Figure 8.

**Figure 8.**
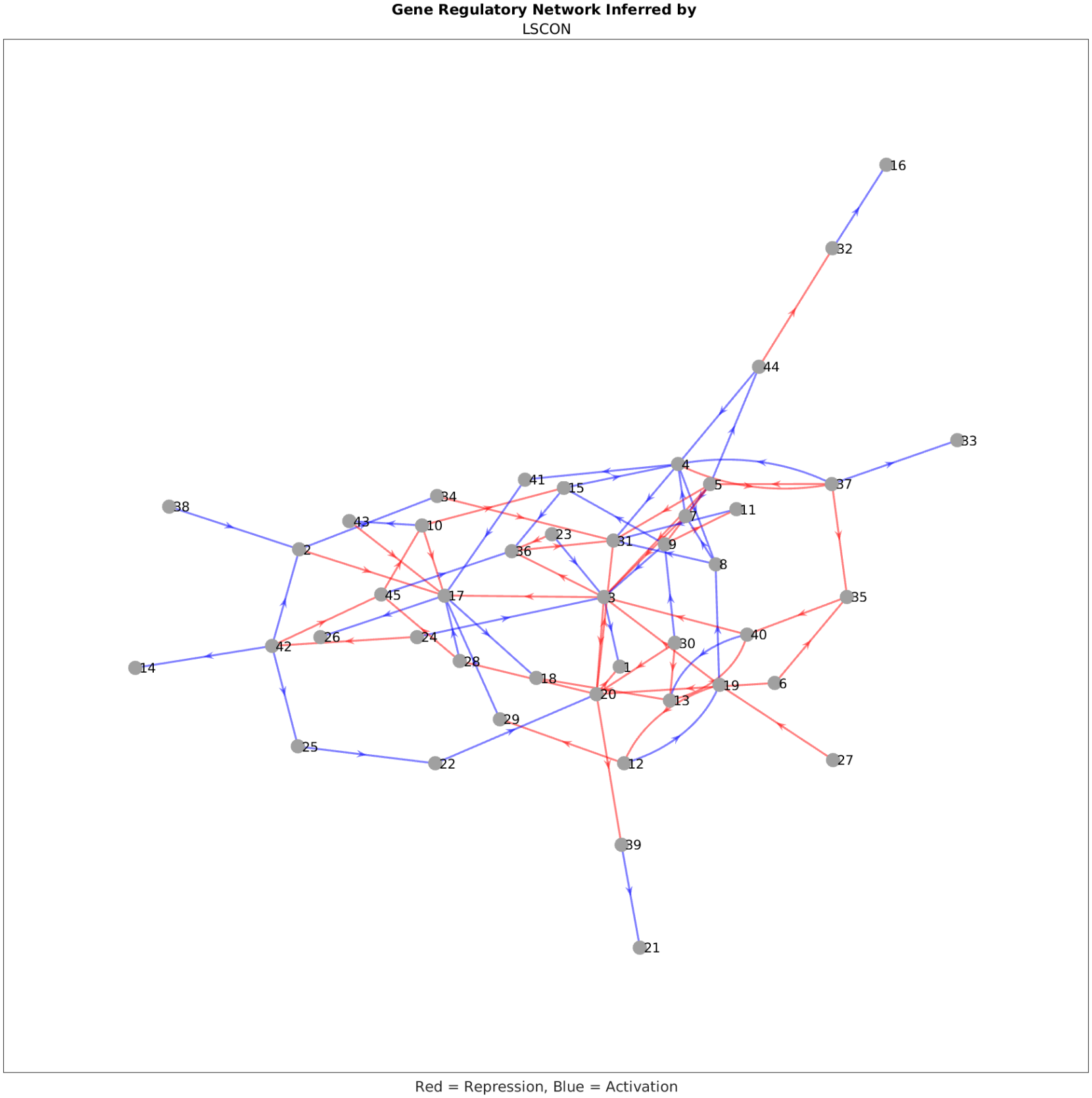
Visualization of a GRN inferred by LSCON from data for 50 genes generated by GeneSPIDER as in section 3.2.

#### 3.7.2. Advanced Visualization: Heatmap of Network Adjacency Matrix

For dense networks or comparative analysis, heatmap visualization is often more informative than node-edge diagrams.

Procedure in MATLAB (See Figure 9):

**Figure 9.**
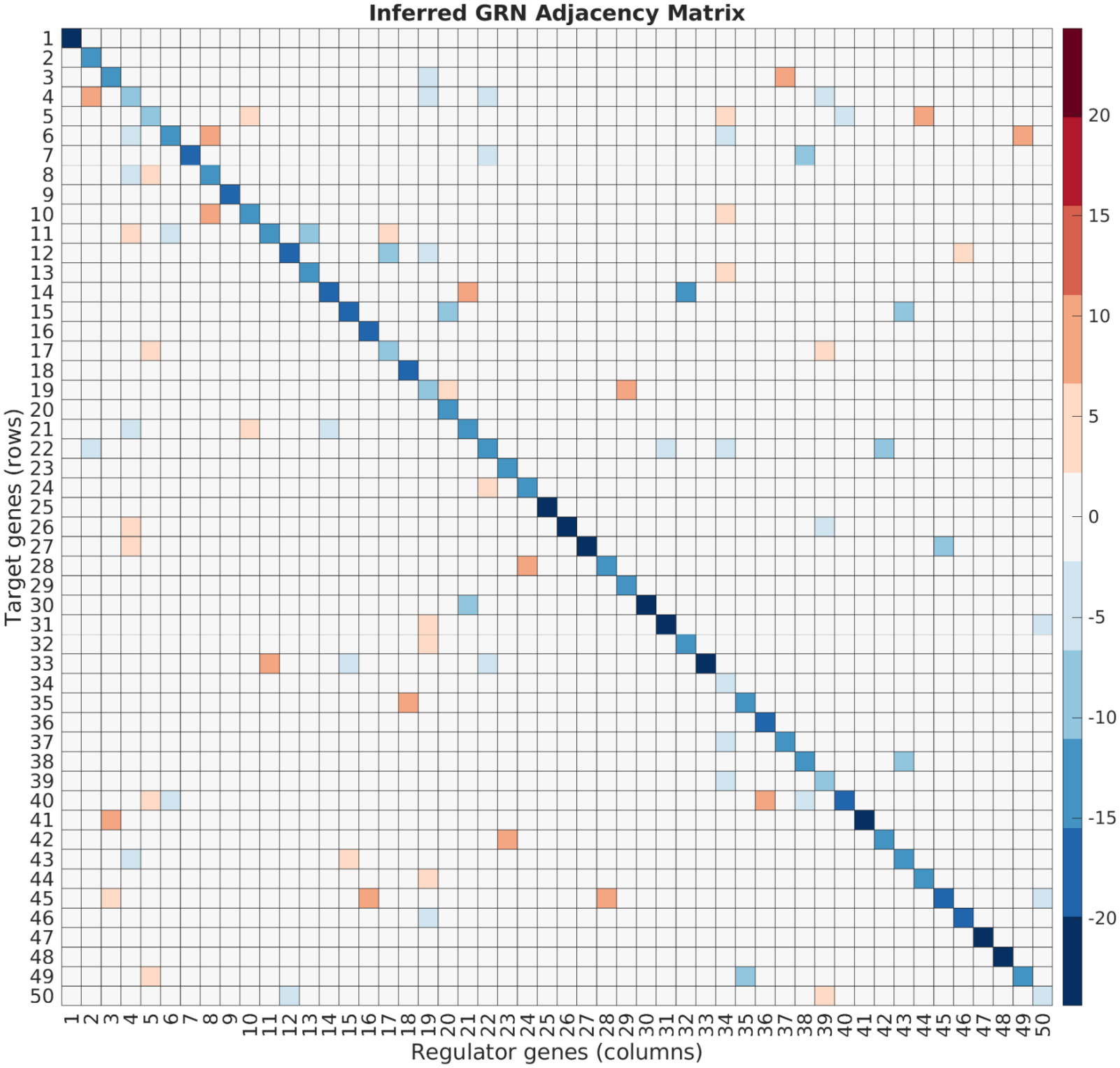
The GRN in Figure 8 shown as a heatmap.

~~~
% Select a network to visualize
Aest_viz = Aest(:, :, 23); % Choose 23rd network in zeta spectrum
% Create heatmap
figure
heatmap(Aest_viz, ‘Colormap’, redbluecmap);
caxis([-max(abs(Aest_viz(:))), max(abs(Aest_viz(:)))]); % Symmetric color scale
% Add labels
xlabel(‘Regulator genes (columns)’);
ylabel(‘Target genes (rows)’);
title(‘Inferred GRN Adjacency Matrix’);
~~~

#### 3.7.3. Comparative Network Visualization

When comparing true and inferred networks, it is useful to visualize true positives, false positives, and false negatives.

Procedure in MATLAB (See Figure 10):

**Figure 10.**
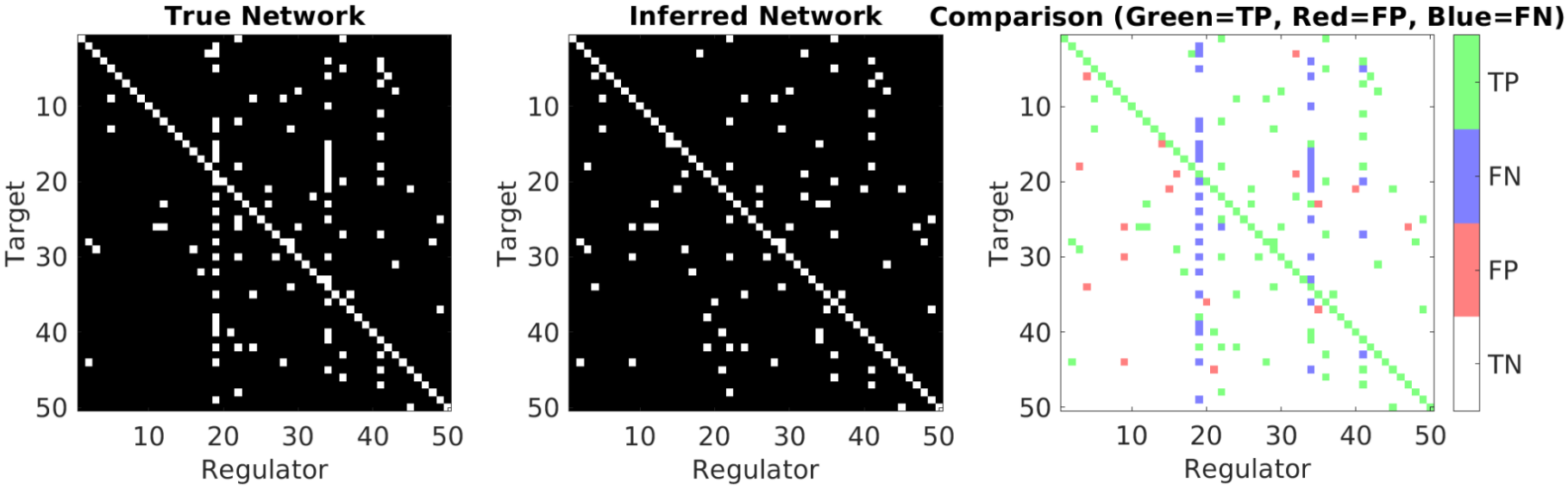
Comparative network visualization as heatmaps, showing true positives (green), false negatives (blue), and false positives (red) in the rightmost panel.

~~~
% Binarize networks for comparison
A_true_bin = (Net.A ~= 0);
Aest_bin = (Aest_viz ~= 0);
% Classify edges
TP = A_true_bin & Aest_bin;         % True positives
FP = ~A_true_bin & Aest_bin; % False positives
FN = A_true_bin & ~Aest_bin; % False negatives
TN = ~A_true_bin & ~Aest_bin; % True negatives
% Create comparison matrix
% 0=TN, 1=FP, 2=FN, 3=TP
comparison = zeros(size(A_true_bin));
comparison(FP) = 1;
comparison(FN) = 2;
comparison(TP) = 3;
% Visualize
figure(‘Position’, [100, 100, 1200, 400]);
subplot(1, 3, 1);
imagesc(A_true_bin); colormap(gca, gray);
title(‘True Network’);
xlabel(‘Regulator’);
ylabel(‘Target’);
axis equal tight;
subplot(1, 3, 2);
imagesc(Aest_bin);
colormap(gca, gray);
title(‘Inferred Network’);
xlabel(‘Regulator’);
ylabel(‘Target’);
axis equal tight;
subplot(1, 3, 3);
imagesc(comparison);
cmap = [1 1 1; 1 0.5 0.5; 0.5 0.5 1; 0.5 1 0.5]; % White, Red, Blue, Green colormap(gca, cmap);
title(‘Comparison (Green=TP, Red=FP, Blue=FN)’);
xlabel(‘Regulator’);
ylabel(‘Target’);
axis equal tight;
colorbar(‘Ticks’, [0.375, 1.125, 1.875, 2.625], …
        ‘TickLabels’, {‘TN’, ‘FP’, ‘FN’, ‘TP’});
~~~

## 4 Notes

### Note 1

If you plan to use GeneSPIDER2 regularly, add the addpath command to your MATLAB startup file (startup.m) so that GeneSPIDER2 is available in every MATLAB session.

### Note 3

Large-scale network generation can take 10-20 minutes for 20,000 genes depending on computer specifications. The large_scalefree function automatically ensures network stability, so additional stabilization is not required.

### Note 4

The scdata function includes many parameters for controlling single-cell data properties. Key parameters include: (i) raw_counts (true/false) determines whether to return UMI counts or log fold-changes, (ii) the dispersion parameter φ controls dropout probability (higher φ = fewer dropouts), (iii) p_NB controls the mean-variance relationship in the negative binomial distribution, and (iv) cluster-related parameters control cellular heterogeneity. Default parameters produce data similar to real Perturb-seq experiments (6).

### Note 6: Choice of inference method

GeneSPIDER2 includes over 20 inference methods divided into two categories: methods that exploit perturbation information (P-matrix methods) and methods that do not. For perturbation-based experiments, P-matrix methods (LSCON, lasso, ridgeco, etc.) generally outperform non-perturbation methods (CLR, ARACNE, GENIE3) (5, 10). However, the optimal method depends on data characteristics including sample size, noise level, and network properties. We recommend benchmarking multiple methods on pilot data.

### Note 7: Regularization parameter selection

The regularization parameter ζ controls the trade-off between network sparsity and fitting error. In practice, the optimal ζ value depends on the true (unknown) network structure. Using a range of ζ values and computing the full precision-recall curve provides more information than selecting a single network. For experimental data where the true network is unknown, consider using nested bootstrap analysis (9) to select edges with controlled FDR rather than choosing a single ζ value.

### Note 8: Scale-free network properties

Real biological GRNs exhibit power-law degree distributions with exponents typically in the range 1.5-2.5 (7). The GeneSPIDER2 default parameters produce networks with properties similar to known biological networks. However, users can adjust the power-law exponent α and other parameters to match specific biological systems. The modularity of generated networks can be controlled through the subGRN size parameter in large-scale generation (6).

### Note 9: Stability issues

If the stabilization procedure fails to converge, this typically indicates that the random network topology is fundamentally unstable. Solutions include: (i) reducing the average sparsity parameter, (ii) regenerating the network with a different random seed, or (iii) using the large-scale generation function which includes automatic stabilization. Note that some network topologies (particularly those with strong positive feedback loops) cannot be stabilized while maintaining the original structure.

### Note 10: Sign distribution

By default, GeneSPIDER2 generates approximately 62% activating edges and 38% repressing edges, based on statistics from the TRRUST database (11). This ratio can be adjusted using optional parameters in the network generation functions. The balance between activation and repression affects network stability and dynamics.

### Note 11: Interpreting AUROC and AUPR

AUROC (Area Under Receiver Operating Characteristic) and AUPR (Area Under Precision-Recall) measure different aspects of inference performance. AUROC is less sensitive to class imbalance and is useful for comparing methods across datasets. AUPR is more informative for highly sparse networks (which most GRNs are) because it focuses on the positive class (edges). A random predictor achieves AUROC = 0.5 regardless of sparsity, but AUPR = (number of edges) / (g^2^) for a random predictor, which is very low for sparse networks. Good inference methods typically achieve AUROC > 0.7 and AUPR > 0.3 on well-powered synthetic datasets (5).

### Note 12: Edge sign prediction

Most inference methods can predict the presence of edges but predicting the correct sign (activation vs. repression) is more challenging. GeneSPIDER2 CompareModels can evaluate sign prediction accuracy separately. For applications where regulatory direction matters (e.g., drug target prediction), sign-aware metrics should be prioritized.

## Acknowledgments

We thank all the authors of the GeneSPIDER2 paper (6), especially M. Garbulowski, for their contributions to the GeneSPIDER2 software and online tutorial.

